# Chain Length-Dependent Atypical Kinetics in the CYP4F-Catalyzed ω-Oxidation of Benzalkonium Chlorides

**DOI:** 10.64898/2026.12.12.773620

**Authors:** Linxi Zhu, Ryan P Seguin, Dieter Lang, Natalia Jungmann, Kona Stefanik, Libin Xu

## Abstract

Benzalkonium chlorides (BACs) are widely used antimicrobials with everyday human exposure. While it is established that BACs are cleared by cytochrome P450 (CYP)-mediated ω-/(ω-1)-hydroxylation, the kinetics of their metabolism by CYPs remain poorly characterized. This study investigated the metabolism of C12, C14, and C16 alkyl chain-length BACs utilizing human liver microsomes (HLM) and recombinant CYP (rCYP) enzymes rCYP4F2 and rCYP4F11, in the presence and absence of human serum albumin (HSA). We demonstrate that BACs exhibit decreased reaction velocity at high substrate concentrations in both HLM and rCYP systems that mimic atypical substrate inhibition kinetics yet appear kinetically distinct. Interestingly, adding HSA to the incubations mitigated this inhibition and restored classical Michaelis-Menten kinetics. We found that rCYP4F11 is the higher-efficiency enzyme for metabolizing shorter-chain BACs, whereas rCYP4F2 plays a more important role in metabolizing longer-chain BACs. While rCYP4F11 exhibited higher *in vitro* intrinsic clearance for all three BACs, physiological protein abundance suggests that CYP4F2 and CYP4F11 isoforms cooperatively metabolize the longer-chain substrates (C14, C16). Finally, we explored the mechanism by which BACs produce kinetic plots that resemble, yet are distinct from, substrate inhibition kinetics. We demonstrate that BACs inhibit non-BAC-metabolizing CYP1A2 and 3A4 through a non-competitive mechanism. Such non-competitive inhibition could explain apparent substrate inhibition kinetics and may reflect a broader ability of BACs to interfere with CYP catalysis, although the mechanism remains to be elucidated. Together, these findings reveal a complex, non-classical inhibitory mechanism and highlight the importance of physiological protein in predicting BAC clearance.

**Significance statement:** The ubiquitous use of benzalkonium chlorides (BAC) has led to widespread human exposure, raising significant concerns regarding their systemic toxicity and potential drug interactions. This study characterizes BAC metabolism in human liver microsomes and recombinant cytochrome P450 enzymes, establishing a framework for understanding the chain length-dependent metabolism and accurately estimating metabolic kinetic parameters.

## Introduction

Benzalkonium chlorides (BACs) are a class of quaternary ammonium compounds widely used as antimicrobials in household and hospital disinfectants, personal care products, pharmaceutical excipients, and sanitation agents in food processing.^1–3^ Commercial BAC formulations are typically mixtures of molecules with varying even-carbon alkyl chains (C8 to C18), with C12-, C14-, and C16-BAC being the most prevalent.^4^ Both the biocidal activity and toxicity of BACs are dependent on the alkyl chain length. Compared to other chain lengths, C12-BAC is most effective against yeasts and fungi, C14-BAC against Gram-positive bacteria, and C16-BAC against Gram-negative bacteria.^5^ Furthermore, all three chain lengths induce stronger cytotoxic effects in mammalian mucosal, corneal, and lung epithelial cells, respectively.^4,6–8^ The widespread use of BACs leads to chronic human exposure through ingestion, inhalation, and dermal contact, resulting in their frequent detection in biological samples. During the COVID-19 pandemic, for instance, BACs were detected in approximately 98% of human blood samples collected from the general US population, and the median BAC concentration increased by 174% relative to the pre-pandemic levels. During the pandemic, blood concentrations of C12-, C14-, and C16-BACs combined reached about 200 nM in highly exposed individuals, while the median blood concentration was 7 nM.^9^

Exposure to BACs is associated with a wide range of adverse health effects, such as corneal neurotoxicity^10^ and respiratory toxicities, including irritation and cellular changes in the nasal cavity and lungs of animal models.^11^ BACs also display reproductive and developmental toxicities, with animal studies demonstrating impaired fertility and the induction of neural tube defects in offspring.^12^ Furthermore, oral exposure to BACs has been shown to alter the gut microbiome composition and disrupt bile acid homeostasis in mice.^13^ At the cellular level, BACs disrupt crucial physiological processes by inhibiting cholesterol and lipid homeostasis ^14^ and inducing mitochondrial dysfunction.^15^ Beyond direct physiological harm, BACs also contribute to the development of antimicrobial resistance.^16,17^ Their environmental impact is similarly significant. Environmental concentrations can be lethal to aquatic organisms, adversely affect plant growth, and cause DNA damage and reproductive impairment in sensitive species.^16,18^ Many of these cellular disruptions are attributed to their fundamental properties as cationic surfactants, which allow them to disrupt biological membranes. This physicochemical characteristic also presents a significant challenge for accurately determining their enzymatic kinetics *in vitro*.

A critical aspect of understanding the systemic risk of BACs is characterizing their metabolism and disposition in humans. In a foundational study from our lab, Seguin et al. identified that BACs undergo two major routes of metabolic clearance by human cytochrome P450 (CYP) enzymes: ω-hydroxylation, primarily by CYP4F2 and potentially CYP4F11, and (ω-1)-hydroxylation, by CYPs 2D6 and 4F12 (Figure 1).^3^ This prior work also established a general trend of chain-length-dependent clearance, with shorter-chain BACs being cleared more rapidly in human liver microsomes (HLM) than longer-chain BACs.^3^ The CYP4F subfamily constitutes a significant portion of the total hepatic P450 content, collectively estimated to be 18%–21%.^19^ The key ω-hydroxylase isoforms, CYP4F2 and CYP4F11, are expressed with average protein concentrations of 14.3 pmol/mg and 8.4 pmol/mg, respectively, in HLM.^20^ The catalytic efficiency of each isoform toward BACs’ chain-length-dependent clearance remains unknown, preventing a clear understanding of their relative importance to BAC metabolism. Furthermore, while BACs are known to be highly protein-bound in human blood, with reported unbound fractions as low as 0.048, 0.149 and 0.172 for C12-, C14- and C16-BAC, respectively, the impact of this binding on metabolic kinetics and clearance is still unknown.^9^

**Figure 1.**
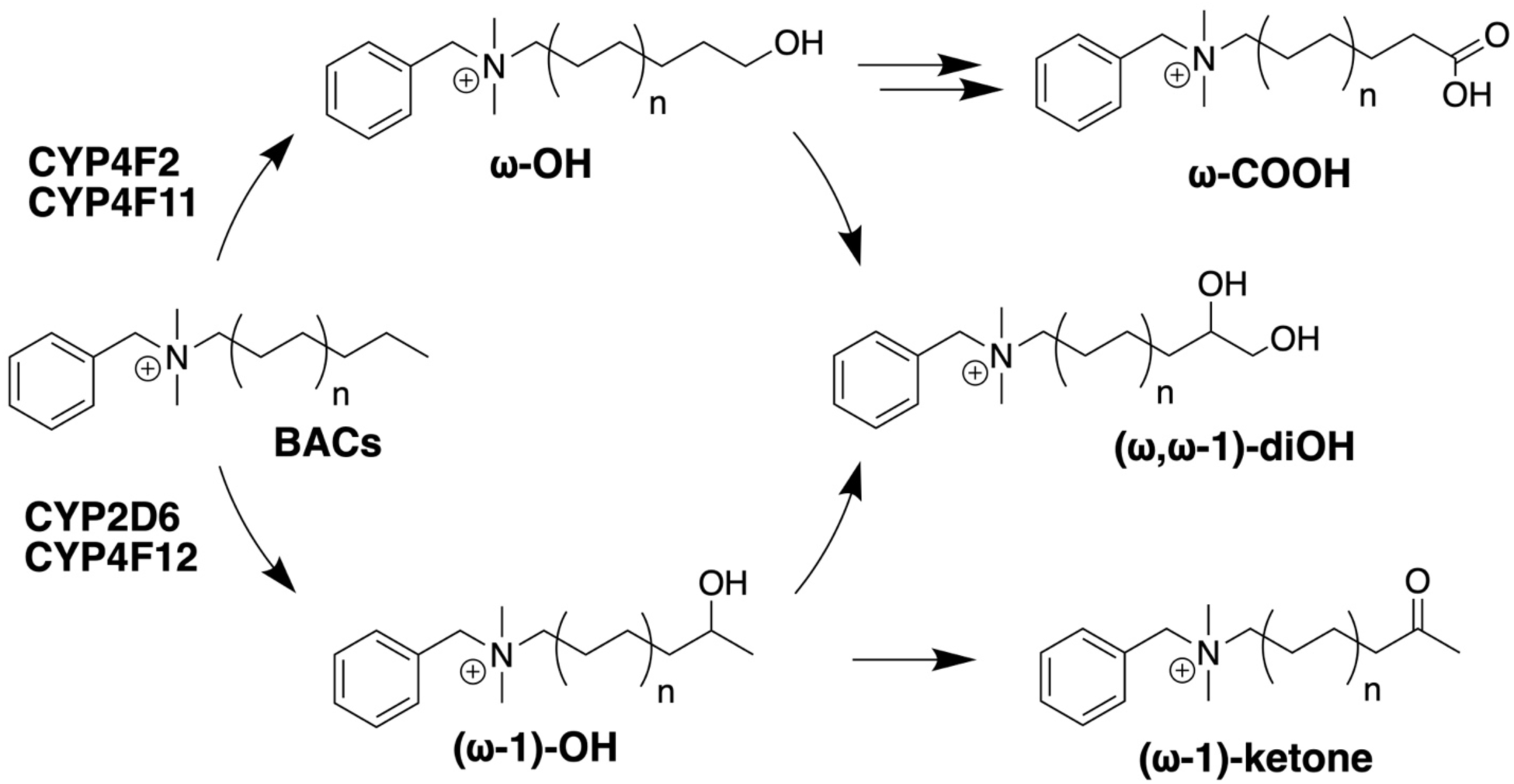
**Metabolic pathway of benzalkonium chlorides.**

In this study, we further characterized the chain length-dependent metabolism of BACs, with a specific focus on ω-hydroxylation. We systematically investigated the metabolic kinetics of the most prevalent chain lengths, C12-, C14-, and C16-BACs, in HLM and recombinant CYP4F2 (rCYP4F2) and rCYP4F11. Our prior work had hypothesized a role for CYP4F11, and this study provides the first experimental evidence for CYP4F11-mediated ω-hydroxylation of BACs. Additionally, we uncovered non-classical enzyme kinetics in the *in vitro* CYP-mediated metabolism of BACs, which suggests that BACs may broadly suppress CYP catalysis at high concentrations. To probe the origin of these atypical kinetics, we took a novel approach of characterizing BAC-mediated inhibition of the non-BAC-metabolizing enzyme CYP1A2 and utilizing a carbon monoxide (CO)-binding assay to assess the general impact of BACs on CYP enzyme activity and stability, respectively. Finally, we examined how these complex kinetics are affected by the presence of human serum albumin (HSA) to understand BAC metabolism in a more physiologically relevant protein-crowded environment. These findings are critical for accurately modeling BAC metabolism and predicting the potential for systemic toxicity and drug-BAC interactions.

## Materials and Methods

### Materials

Optima LC-MS grade acetonitrile, water, formic acid, and ammonium formate used in liquid chromatography were purchased from Fisher Scientific (Santa Clara, CA). BACs of various alkyl chain lengths (C8-, C12-, C14-, and C16-BAC), and all synthetic reagents and starting materials were purchased from Sigma-Aldrich (St. Louis, MO). Deuterated internal standards (d_7_-C10-BAC, d_7_-C12-BAC, d_7_-C14-BAC, and d_7_-C16-BAC) were synthesized according to previously established methods.^14^ Biological reagents including pooled HLM, rCYP4F2 and rCYP1A2 enzymes (EasyCYP^TM^ Bactosomes^TM^) were sourced from BioIVT, LLC (Hicksville, NY). The bactosome systems consisted of CYP enzyme co-expressed in E. coli with human cytochrome P450 reductase and, for rCYP4F2 and rCYP3A4, supplemented with purified human cytochrome b_5_ (whereas rCYP1A2 was not). Reduced NADPH co-factor was purchased from Oriental Yeast (Tokyo, Japan).

### Expression of CYP4F11

Human CYP4F11 was expressed in High Five™ (BTI-TN-5B1-4) insect cells (Gibco, ThermoFisher Scientific) that were infected with baculovirus construct containing CYP4F11 and human oxidoreductase cDNA. To express the proteins, High Five™ cells were diluted to a concentration of 2 x 10^6 cells/ml, and 400 ml of cells were used for each infection in 1000 ml Erlenmeyer flasks. Prior to infection with recombinant baculovirus, cultures were supplemented with hemin, δ-aminolevulinic acid, and ferric citrate (final concentrations 1 μg/ml, 100 μM, and 25 μM, respectively). Cells were harvested 48 hours post-infection. The resulting pellet was immediately processed for microsomal fraction preparation. The microsomal fraction, containing both enzymes, was isolated through differential centrifugation, gently homogenized in storage buffer (50 mM phosphate buffer, pH 7.5, and 250 mM sucrose), snap frozen in liquid nitrogen, and stored at -80°C. The expression of CYP4F11 protein was verified by Western blot analysis. The specific content of CYP4F11 was measured by reduced carbon monoxide difference spectroscopic analysis as described by Omura and Sato (1964), and was diluted to 1000 pmol/mL. The total protein concentration was determined to be 13.7 mg/mL using the Pierce™ BCA Protein Assay Kit (Thermo Scientific).

### In Vitro rCYP and HLM incubation

Incubations were conducted in 100 mM potassium phosphate buffer (KPi, pH 7.4) in 96-well polypropylene plates. Enzymatic reactions using pooled HLM or rCYP enzymes were pre-warmed at 37°C for 3 min in a water bath. Reactions were initiated by the addition of NADPH cofactor dissolved in KPi; control experiments (-NADPH) received KPi vehicle only. All product formation rates were determined under initial-velocity conditions, where the rate of product formation was linear with time. For BAC metabolic kinetics in pooled HLM, rCYP4F2, and rCYP4F11, incubation times were optimized across systems for each chain length to maintain linearity (up to 5.5 min for C12-BAC, 6 min for C14-BAC, and 7.5 min for C16-BAC). The final DMSO concentration was maintained at 0.5% (v/v). For CYP1A2 and CYP3A4 inhibition assays, incubation times were 10 min for phenacetin O-deethylation and 5 min for midazolam 1-hydroxylation. Probe substrates were prepared in methanol stocks (final concentration, 0.2% v/v), while BACs were prepared in DMSO stocks (final concentration, 0.4% v/v), resulting in a total organic solvent concentration of 0.6% (v/v). Specific microsomal protein concentrations and substrate concentrations are detailed in the Results section and corresponding figure legends. Reactions were terminated by the addition of ice-cold acetonitrile containing internal standards. Quenched mixtures were centrifuged at 4,000 rpm for 10 min at 4°C. The resulting supernatant was diluted in water: methanol mixtures prior to LC-MS/MS analysis at a 2:1 (v/v) ratio for BAC kinetic assays and a 1:1 (v/v) ratio for rCYP1A2 and rCYP3A4 inhibition assays.

### CO-binding spectrum

UV-Vis spectroscopy was performed on an Olis-modernized Aminco DW-2 spectrophotometer (Olis, Bogart, GA) operated in split-beam mode. The sample temperature was maintained at 37°C using a Julabo F30-C compact refrigerated circulator (Julabo USA, Inc., Allentown, PA). HLM was thawed on ice and diluted into 0.1 M potassium phosphate buffer (pH 7.4) to a final protein concentration of 0.8 mg/mL. DMSO for control or C14-BAC (stock in DMSO) for experiment group were then added. The incubation mixtures contained either 200 µM C14-BAC (treatment) or an equivalent volume of DMSO (vehicle control), maintaining a final solvent concentration of 0.5% (v/v) DMSO in all samples. To initiate the reaction, dithionite was added to the mixture. The solution was immediately divided into two 1-cm pathlength quartz cuvettes (0.45 mL total volume per cuvette), which were then loaded into the spectrophotometer. Baseline scans were performed from 500 to 400 nm at 1-nm intervals at a scan rate of ∼1 scan per minute to ensure stability. CO gas was then immediately and gently bubbled into the sample cuvette, and the resulting spectrum recorded. For all recorded spectra, the absorbance at 490 nm was set to 0 Abs by subtraction to correct for instrument signal drift.

### Quantification of BAC metabolites by LC-MS/MS

Quantification of BAC metabolites was determined via an Acquity UPLC system coupled with a Synapt XS Ion Mobility Time-of-Flight (Q-TOF) Mass Spectrometer (Waters Corporation, Milford, MA). Analyte separation was performed at a flow rate of 0.400 mL/min on a Thermo Hypersil GOLD C18 column (100×2.1 mm, 1.9-μm particle size) at room temperature. The mobile phase consisted of solvent A (0.1% formic acid, 2 mM ammonium formate in water) and solvent B (acetonitrile). Analyte-specific 14-minute gradient elutions were applied as follows: for C12-BAC, 0 min, 20% B; 10 min, 80% B; 11–12 min, 100% B; 12.5–14 min, 20% B; for C14-BAC, 0 min, 25% B; 10 min, 85% B; 11–12 min, 100% B; 12.5–14 min, 25% B; and for C16-BAC, 0 min, 30% B; 10 min, 80% B; 11–12 min, 100% B; 12.5–14 min, 30% B.

The mass spectrometer was operated in ESI (+) mode with a source temperature of 150°C and capillary voltage set at 2.5 kV. Additional source parameters were set as follows: desolvation temperature: 500°C, cone gas flow: 50 L/h, nebulizer gas flow: 6.5 bar, desolvation gas flow: 1000 L/h, cone voltage: 30 V, and source offset: 10 V. Ions with *m/z* values in the 50-1200 range were acquired with the mass analyzer set to “Resolution” mode. The mass detector was calibrated using sodium formate cluster ions by infusing a sodium formate solution. During data acquisition, leucine-enkephalin lock mass (MH^+^ 556.2771 *m/z*) was sampled at regular intervals and applied as a mass correction reference. The resulting peak areas were integrated using the TargetLynx application manager in MassLynx Mass Spectrometry Software (Waters Corporation).

### Data Analysis

Data are presented as the mean ± standard deviation (SD) and include a minimum of 3 replicates (n= 3) as specified in figure captions. Data visualization, statistical analyses, and nonlinear regression analyses were completed in GraphPad Prism (GraphPad Software, La Jolla, CA). Statistical significance was assessed using a two-way ANOVA followed by Tukey’s test to correct for multiple comparisons. Based on the Cheng-Prusoff equation for competitive inhibition, the relationship between the absolute inhibitory constant (*K*_i_), substrate concentration ([S]) and the half-maximal inhibitory concentration (IC_50_) is defined as:

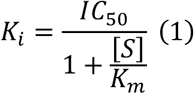

Assuming a competitive inhibition mechanism where *K*_i_ and the Michaelis-Menten constant *K_m_* remain constant, the theoretical ratio of IC_50_ values obtained at two distinct substrate concentrations ([S]_1_ and [S]_2_) can be derived as follows:

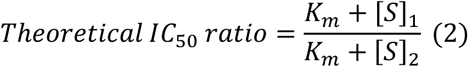

## Results

### Metabolic Kinetics of BACs in Human Liver Microsomes

The ω- and (ω−1)-hydroxylation kinetics of C12-, C14-, and C16-BAC were investigated in HLM (0.2 mg/mL) across a substrate concentration range of 0.125 to 128 µM (Figure 2A-F). For C12-BAC, both ω- and (ω-1)-hydroxylation showed a decline in velocity at higher substrate concentrations, which was best described statistically by the substrate inhibition model. In contrast, the kinetics for C14- and C16-BAC were best fitted by the standard Michaelis-Menten model. Despite this statistical preference, a decrease in reaction velocity was also observed across all biological replicates for both C14- and C16-BAC at the highest concentration tested (128 µM), suggesting a tendency toward inhibition consistent with C12-BAC. Additionally, all Eadie-Hofstee plots were nonlinear (biphasic), indicating the participation of two or more microsomal P450 enzymes in most cases (Supplemental Fig. 1).

**Figure 2.**
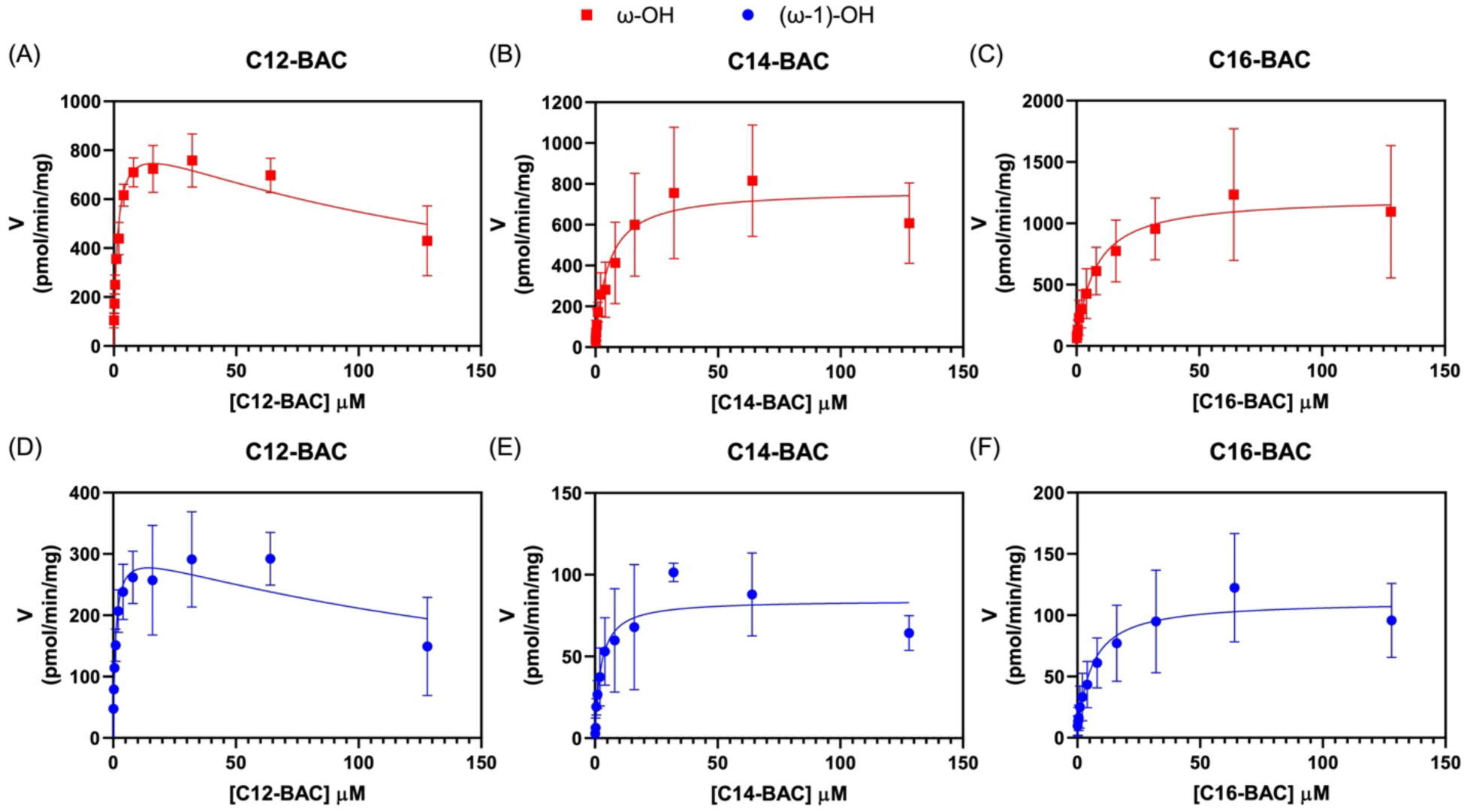
Kinetics of BAC ω- and (ω−1)-hydroxylation in HLM. Initial rates of ω-hydroxylation (A-C) and (ω−1)-hydroxylation (D-F) for C12-, C14-, and C16-BAC, respectively, were determined in NADPH-supplemented HLM (0.2 mg/mL) across a substrate concentration range of 0.125 to 128 μM. Velocities at each concentration were determined by linear regression of the initial linear phase of product formation. Data points represent the mean ± standard deviation (SD) (n = 3), whereas solid lines/curves are from model fitting. When not visible, error bars are contained within the data point.

Kinetic parameters and microsomal intrinsic clearance (*CL*ᵢₙₜ = *V*_max_/*K*_m_) values derived from these best-fit models are summarized in Table 1. Apparent *K*ₘ values showed a chain-length dependency, increasing with BAC alkyl chain length for both the ω and ω-1 pathways, suggesting that shorter-chain BACs are higher-affinity substrates. Overall, the estimated intrinsic clearance in HLM indicated more rapid metabolism for the shorter-chain C12-BAC relative to C14- and C16-BAC. The clearance of C12-BAC was also more evenly split between the ω and ω-1 pathways, while C14 and C16 BACs displayed an increasing preference for ω-oxidation. Furthermore, for C12-, C14-, and C16-BAC, respectively, the intrinsic clearance estimates for ω-hydroxylation were approximately 1.8-, 4.4-, and 8.3-fold higher than those for (ω-1)-hydroxylation, indicating that the ω-hydroxylation was preferred for all chain lengths and became increasingly dominant as the alkyl chain length increased.

**Table 1.** Summary of in vitro apparent kinetic parameters for BAC ω- and (ω−1)-hydroxylation in HLM. Data are presented as best-fit estimates with the standard error (SE) in parentheses (n = 3).

|  | (ω -1)-OH |  |  | ω-OH |  |  |
|  | *V*<sub>max</sub><br>(pmol/min/mg) | *K*<sub>m</sub><br>(μM) | *CL*<sub>int</sub><br>(μL/min/mg) | *V*<sub>max</sub><br>(pmol/min/mg) | *K*<sub>m</sub><br>(μM) | *CL*<sub>int</sub><br>(μL/min/mg) |
|---|---|---|---|---|---|---|
| C12-BAC | 315.1<br>(264.7 - 383.9) | 1.0<br>(0.5 - 1.9) | 321.4<br>(192.1 - 558.0) | 891.5<br>(788.0 – 1024.0) | 1.6<br>(1.0 - 2.4) | 567.5<br>(419.9 – 780.3) |
| C14-BAC | 84.4<br>(71.6 - 98.7) | 2.3<br>(1.1 - 4.7) | 36.1<br>(19.5 – 69.4) | 770.1<br>(634.2 - 928.8) | 4.9<br>(2.2 - 10.2) | 157.5<br>(85.2 – 311.1) |
| C16-BAC | 111.5<br>(91.5 - 135.6) | 5.4<br>(2.4 - 11.7) | 20.7<br>(11.0 – 41.5) | 1214<br>(991.4 – 1491.0) | 7.1<br>(3.2 - 15.3) | 170.3<br>(92.5 – 330.4) |

### Metabolic Kinetics of BACs by rCYP4F2 and the Impact of Albumin

To characterize the contribution of individual CYP isoforms to BAC ω-hydroxylation, we first examined the kinetics of C12-, C14-, and C16-BAC metabolism using rCYP4F2. Consistent with our previous report,^3^ CYP4F2 preferentially metabolized longer-chain BACs, exhibiting substantially higher ω-OH metabolite formation rates for C14- and C16-BAC compared to C12-BAC (Figure 3). As expected for an ω-hydroxylase,^20,21^ the formation of the (ω-1)-OH metabolite was negligible (Supplemental Fig. 2), resulting in a significantly higher ω- to (ω-1)-hydroxylation ratio than that observed in the HLM system. Unlike the HLM system, rCYP4F2 displayed a steep decline in reaction velocity at high substrate concentrations (> 16 µM) for all three chain lengths (Figure 3). A near-complete loss of activity was observed at concentrations exceeding 32 µM for C14- and C16-BAC.

**Figure 3.**
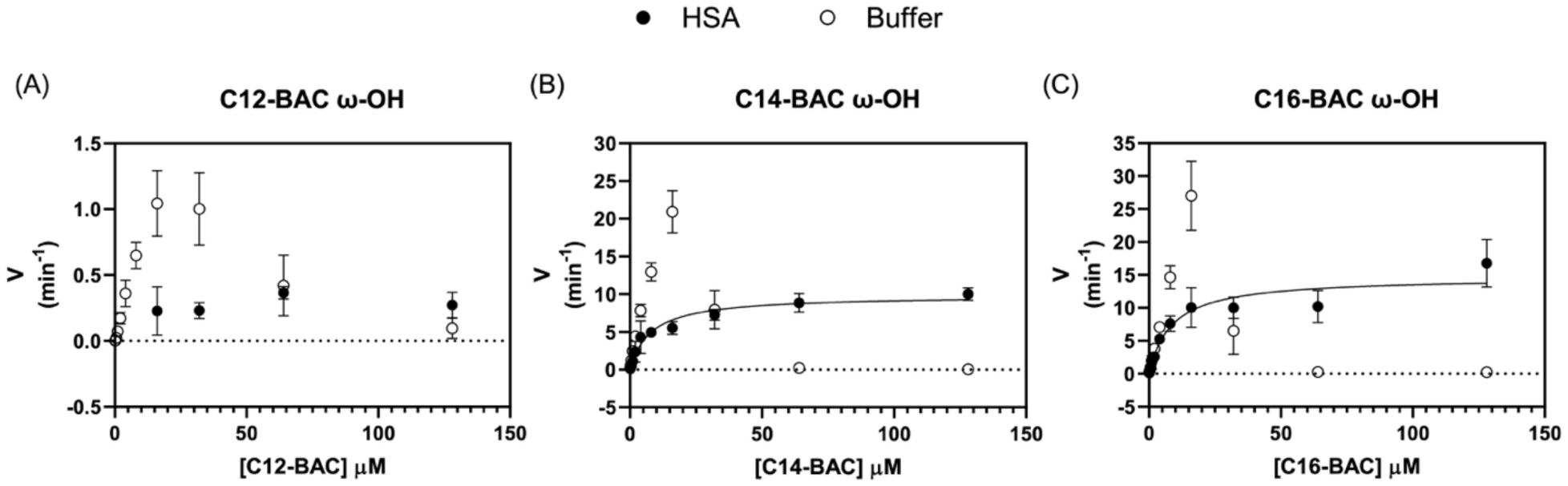
Kinetics of BAC ω-hydroxylation in rCYP4F2 in the absence and presence of HSA. Initial rates of ω-hydroxylation for (A) C12-BAC, (B) C14-BAC, and (C) C16-BAC were measured in NADPH-supplemented rCYP4F2 (5 nM) across a substrate concentration range of 0.125 to 128 μM in the absence (open circles) or presence (closed circles) of HSA. Velocities at each concentration were determined by linear regression of the initial linear phase of product formation. Data points represent the mean ± standard deviation (SD) (n = 3), whereas solid lines/curves are from model fitting. When not visible, error bars are contained within the data point.

These atypical kinetics prevented classical model fitting and the accurate determination of kinetic parameters. However, the addition of human serum albumin (HSA) has been reported to convert substrate inhibition kinetics to a Michaelis-Menten kinetic profile for other CYP reactions, such as 1-OH-midazolam formation.^22^ Therefore, to overcome this severe inhibition and better mimic physiological conditions, 315 µM HSA (∼2% w/v) was added to the incubations as previously reported.^22^ As shown in Figure 2.3, the addition of HSA reduced the reaction velocities for all three BACs at lower substrate concentrations but effectively mitigated the severe substrate inhibition seen at higher substrate concentrations. Regardless of the presence or absence of HSA, 12-BAC was a poor substrate of rCYP4F2 and its kinetic parameters could not be reliably determined. For C14- and C16-BAC, the presence of HSA enabled fitting of the kinetics of ω-OH metabolite formation using the Michaelis-Menten equation. Both turnover numbers (*k*_cat_) and catalytic efficiency (*k*_cat_/*K*_m_) increased with chain length, demonstrating that rCYP4F2 has a higher catalytic efficiency for longer-chain BACs (Table 2).

**Table 2.** Summary of in vitro kinetic parameters of BACs ω-OH formation in rCYP4F2 in the presence of albumin. Data are presented as best-fit estimates with the 95% confidence interval in parentheses (n = 3).

|  | rCYP4F2 (HSA) |  |  |
|  | *k*<sub>cat</sub><br>(min<sup>-1</sup>) | *K*<sub>m</sub><br>(μM) | *k*<sub>cat</sub>/*K*<sub>m</sub><br>(min<sup>-1</sup>μM<sup>-1</sup>) |
|---|---|---|---|
| C12-BAC | - | - | - |
| C14-BAC | 9.82<br>(8.81 - 10.99) | 7.94<br>(5.22 - 12.09) | 1.24<br>(0.88 – 1.74) |
| C16-BAC | 14.65<br>(12.61 - 17.16) | 8.55<br>(4.88 - 15.21) | 1.71<br>(1.09 – 2.71) |

### Metabolic Kinetics of BACs in rCYP4F11 Supplemented with Albumin

Preliminary evaluations of rCYP4F11 in buffer (without HSA) demonstrated a near-complete loss of enzyme activity at the higher BAC substrate concentrations, similar to our observations with rCYP4F2, which dissuaded any attempt to characterize kinetics in the absence of HSA. Therefore, the hydroxylation kinetics of BACs in rCYP4F11 were also evaluated in the presence of HSA (Figure 4). Consistent with rCYP4F2, ω-hydroxylation was the dominant metabolic pathway for rCYP4F11, with negligible formation of the (ω-1)-OH metabolites (Supplemental Fig. 3). In contrast to rCYP4F2, which showed limited metabolism of C12-BAC, rCYP4F11 exhibited robust ω-hydroxylation activity with all three BAC chain lengths. C12- and C14-BAC ω-hydroxylation were both best fitted by the substrate inhibition model, whereas C16-BAC ω-hydroxylation was best described by the Michaelis-Menten model.

**Figure 4.**
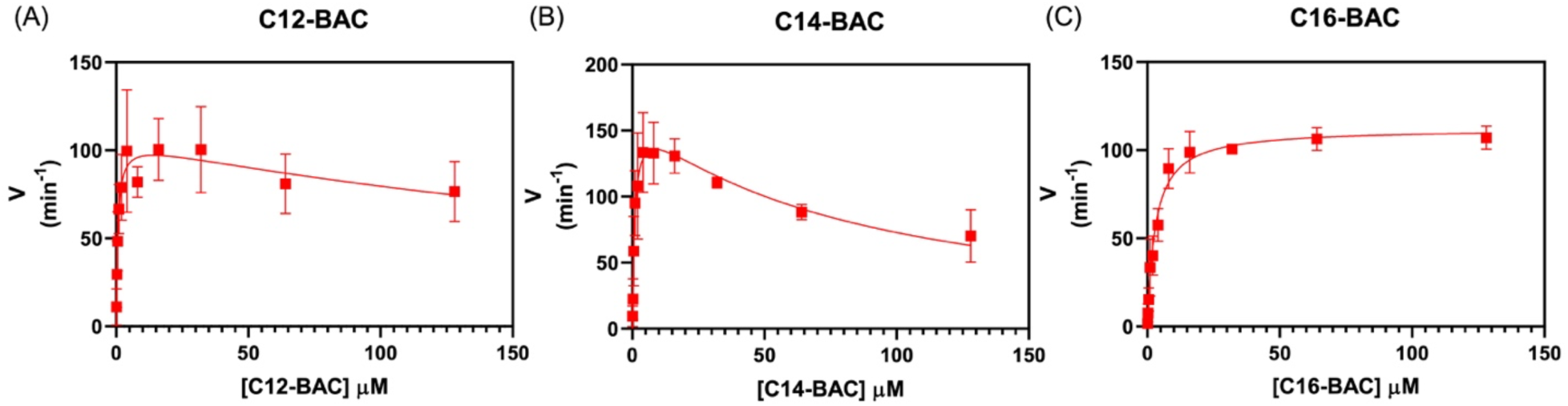
Kinetics of BAC ω-hydroxylation in rCYP4F11 in the presence of HSA. Initial rates of ω-hydroxylation for (A) C12-BAC, (B) C14-BAC, and (C) C16-BAC were measured in NADPH-supplemented rCYP4F11 (1 nM) across a substrate concentration range of 0.125 to 128 μM. Velocities at each concentration were determined by linear regression of the initial linear phase of product formation. Data points represent the mean ± standard deviation (SD) (n = 3), whereas solid lines/curves are from model fitting. When not visible, error bars are contained within the data point.

The estimated kinetic parameters (Table 3) indicate that CYP4F11 is a high-affinity enzyme for BAC ω-hydroxylation, with *k*_cat_ more than 10-fold higher than that of rCYP4F2 across all substrates. Additionally, rCYP4F11 displayed sub-micromolar *K*_m_ values for C12- and C14-BAC (0.63 µM and 0.95 µM, respectively), with affinity decreasing for the longer-chain C16-BAC (3.01 µM). Under our experimental conditions, rCYP4F11 showed significantly higher catalytic efficiency in metabolizing BACs than rCYP4F2.

**Table 3.**
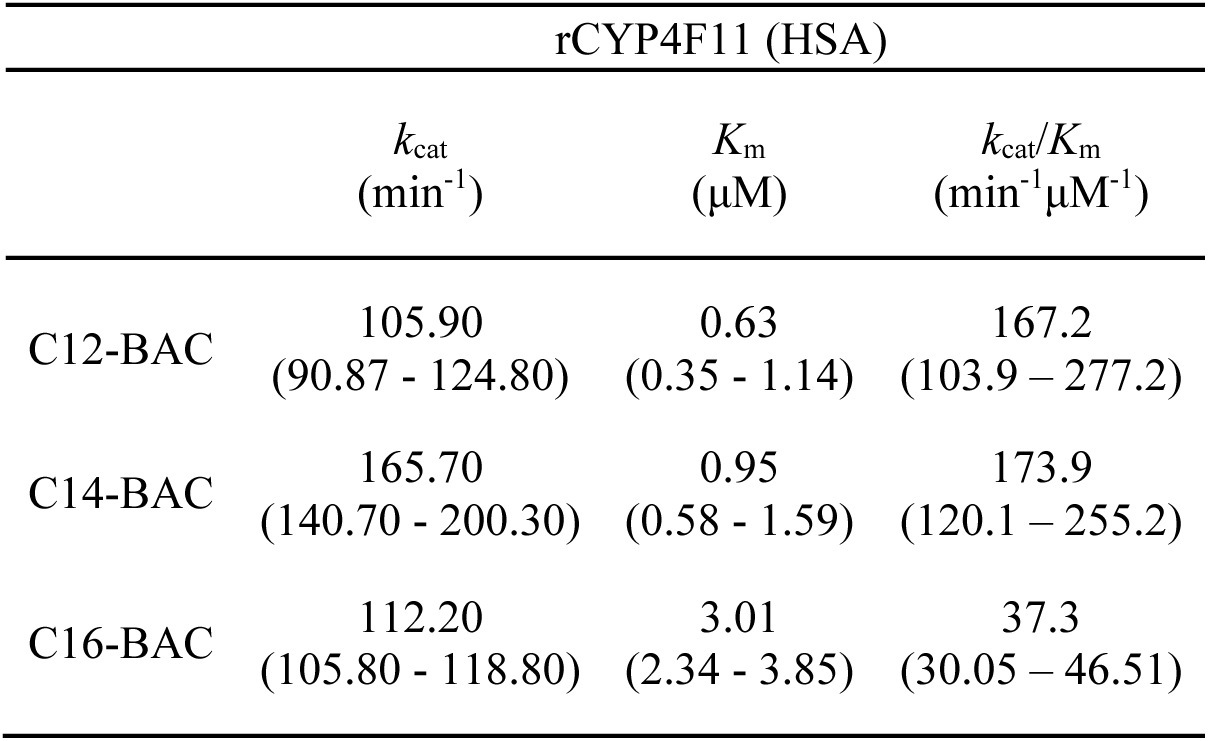
Summary of in vitro kinetic parameters of BACs ω-OH formation in rCYP4F11 in the presence of albumin. Data are presented as best-fit estimates with the 95% confidence interval in parentheses (n = 3).

### Investigation of a Non-Classical CYP Inhibition Mechanism

The complex kinetic behavior observed in our rCYP enzymes in the absence of HSA was not adequately described by classical enzyme kinetic models. Furthermore, inhibition of enzymatic activity at high BAC substrate concentrations was observed in both the ω- and (ω-1)-hydroxylation reactions in HLM. These findings suggest that the observed inhibition was not standard substrate inhibition (in rCYPs) or enzyme-specific (in HLM). This led to the hypothesis that BACs could, at high concentrations, exert a broader, system-wide impact on CYP activity, rather than acting through a classical mechanism of inhibition.

To test this hypothesis, the impact of C12- and C16-BAC was investigated in two recombinant human P450 isoforms: rCYP1A2, which does not metabolize BACs, and rCYP3A4, which does not metabolize C16-BAC and exhibits only minor catalytic activity toward shorter-chain C10-BAC.^3^ For each enzyme, probe substrate reactions were evaluated at two distinct substrate concentrations: one near the experimentally determined *K*_m_ and another well above *K*_m_ (32-fold higher than the low concentration). The theoretical IC_50_ fold change was estimated based on the Cheng-Prusoff equation (Eq. 1 & 2).

In rCYP1A2, the probe reaction phenacetin O-deethylation (*K*_m_ = 22.89 µM, Supplemental Fig. 4)^23^ was measured at 16 µM and 512 µM phenacetin concentrations. Assay validity was confirmed using the competitive CYP inhibitor benzylimidazole,^24^ which exhibited a robust 23.7-fold shift in IC_50_ from 0.54 µM at 16 µM phenacetin to 12.81 µM at 512 µM phenacetin (Figure 5A). This 23.7-fold shift confirmed the large rightward shift expected from Cheng-Prusoff equation (predicted 13.8-fold shift, Eq. 1 & 2).

**Figure 5.**
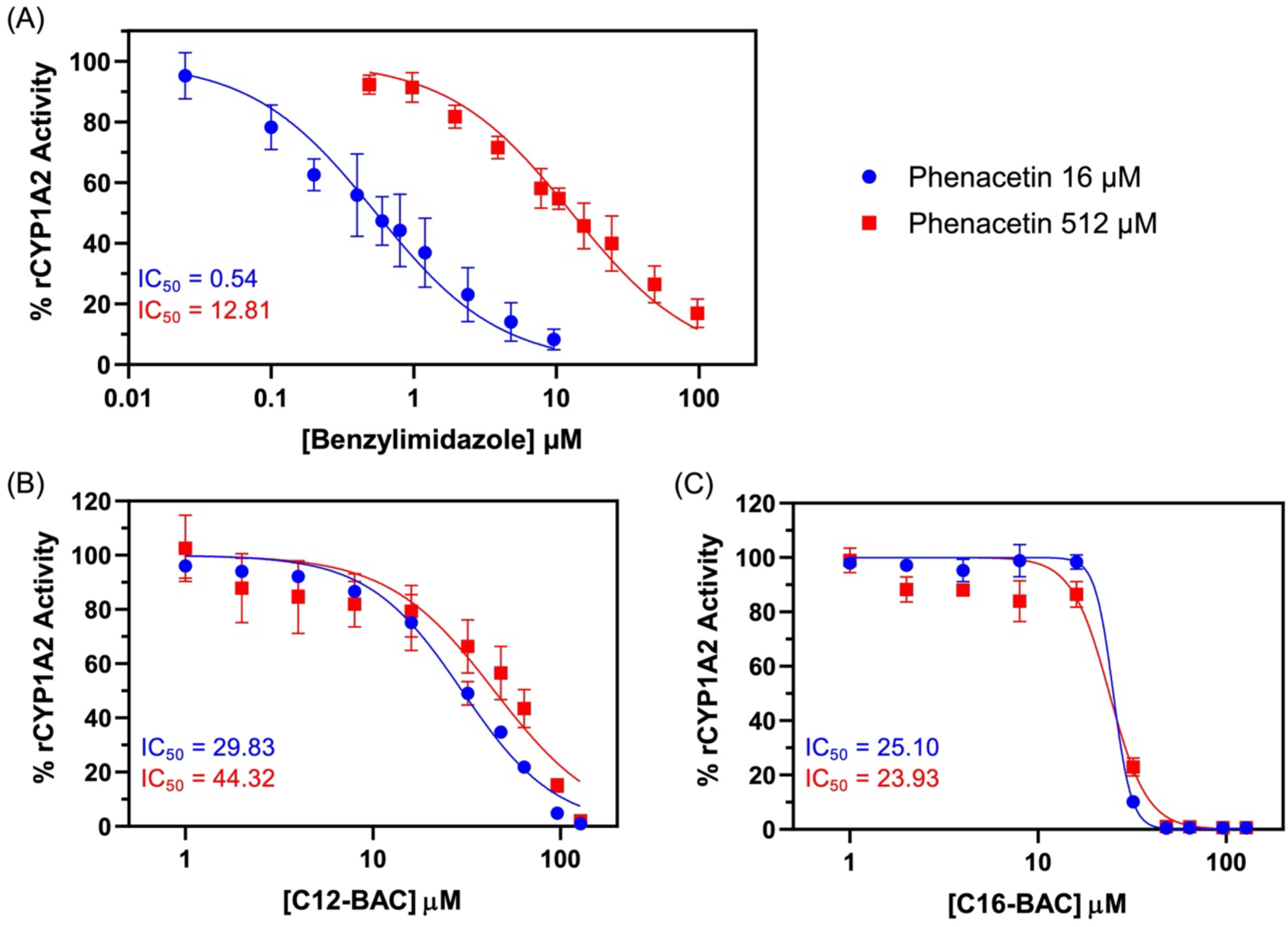
Inhibition of rCYP1A2-mediated phenacetin O-deethylation by (A) the competitive inhibitor control, benzylimidazole (B) C12-BAC, and (C) C16-BAC. Reactions were conducted within 10 nM rCYP1A2 at two phenacetin concentrations: 16 µM (blue circles) and 512 µM (red squares). Data points represent the mean ± SD (n = 3), and solid curves represent nonlinear regression fits. Estimated IC_50_ values (µM) are shown in each panel.

In contrast, while both C12- and C16-BAC inhibited rCYP1A2 activity in a concentration-dependent manner, their dose-response curves showed no significant shift between the two phenacetin concentrations (Figure 5B, C). For C16-BAC, the estimated IC_50_ remained unchanged (IC50 ratio ∼ 1.0) despite the 32-fold increase in substrate concentration, measuring 25.10 µM at 16 µM phenacetin and 23.93 µM at 512 µM phenacetin. Similarly, C12-BAC showed only a minimal shift, changing from 29.83 µM at 16 µM phenacetin to 44.32 µM at 512 µM phenacetin (IC_50_ ratio ∼ 1.5). This shift was negligible compared to the 23.7-fold shift observed for the competitive control benzylimidazole. The absence of a significant IC_50_ shift for both BACs indicates a non-competitive mechanism, ruling out direct competition for the active site as the mechanism of inhibition.

Furthermore, the inhibition profiles of the two BACs are different. The inhibition by C16-BAC was characterized by an extremely steep dose-response relationship. A more than 70% decrease in rCYP1A2 activity was observed as its concentration increased from 16 µM to 32 µM, resulting in estimated Hill coefficients of 4.3 and 9.0 at the high (512 µM) and low (16 µM) phenacetin concentrations, respectively. In contrast, C12-BAC exhibited a more gradual inhibitory profile (Hill coefficient around 1.5 to 1.7).

In rCYP3A4, midazolam was used as the probe substrate at 2 µM and 64 µM. Because 1-OH-midazolam formation exhibits substrate inhibition kinetics in rCYP3A4 (*K*_m_ = 1.61 µM, Supplemental Fig. 5) whereas 4-OH-midazolam formation follows classical Michaelis-Menten kinetics (*K*_m_ = 8.23 µM, Supplemental Fig. 5), both pathways were monitored in parallel. Miconazole was selected as the positive control for rCYP3A4 competitive inhibition. As expected for competitive inhibition, increasing midazolam from 2 µM to 64 µM shifted the miconazole IC_50_ 8.0-fold from 0.07 µM to 0.56 µM for 1-OH-midazolam (Supplemental Fig. 6A) and 6.3-fold from 0.06 µM to 0.38 µM for 4-OH-midazolam (Supplemental Fig. 6B), closely aligning with the 7.1-fold theoretical Cheng-Prusoff prediction.

Similar to rCYP1A2, both C16-BAC and C12-BAC showed minimal IC_50_ shifts (<2-fold) across a 32-fold increase in midazolam concentration, in contrast to miconazole, confirming that BAC inhibition remains predominantly non-competitive in rCYP3A4 as well. Specifically, the IC_50_ of C16-BAC shifted only 1.3-fold for 1-OH-midazolam (25.36 µM to 32.67 µM, Supplemental Fig. 6C) and 1.4-fold for 4-OH-midazolam (18.65 µM to 26.65 µM, Supplemental Fig. 6D). Consistent with its steep cooperative dose-response profile in rCYP1A2, C16-BAC also has high Hill coefficients across both rCYP3A4 pathways, measuring 4.5 and 6.6 for 1-OH-midazolam, and 3.9 and 5.3 for 4-OH-midazolam at 2 µM and 64 µM midazolam, respectively.

Likewise, C12-BAC showed only minor IC_50_ shifts of ≥ 1.5-fold for 1-OH-midazolam (82.80 µM to ≥ 125.80 µM, Supplemental Fig. 6E) and 1.9-fold for 4-OH-midazolam (24.74 µM to 47.47 µM, Supplemental Fig. 6F). However, unlike C16-BAC, C12-BAC displayed distinct, pathway- and substrate concentration-dependent curve shapes and Hill coefficients in rCYP3A4. For 1-OH-midazolam formation, C12-BAC showed a standard inhibition curve at 2 µM midazolam (Hill coefficient ∼ 1.0), whereas at 64 µM midazolam it modestly induced enzyme activity (up to ∼125% activity of control) across intermediate C12-BAC concentrations (4 – 64 µM), followed by a steep decline above 64 µM (Hill coefficient ∼ 6.4). For 4-OH-midazolam formation, C12-BAC produced a shallow inhibition curve at 2 µM midazolam (Hill coefficient = 0.65) that transitioned to a standard dose-response curve at 64 µM midazolam (Hill coefficient ∼ 1.0).

To further probe the mechanism of this non-classical inhibition, the impact of C14-BAC on the cytochrome P450-carbon monoxide (CO) difference spectrum was investigated in HLM. In the presence of 200 µM C14-BAC, no significant changes were observed in the dithionite-reduced P450-CO binding spectrum compared to the DMSO control (Figure 6). This finding indicates that C14-BAC does not directly cause the conversion of P450 to P420, nor does it denature the P450 enzyme under these conditions.^25^ Taken together, these findings suggest that BACs exert their inhibitory effect through a non-competitive mechanism that does not involve the irreversible denaturation of the P450 enzymes.

**Figure 6.**
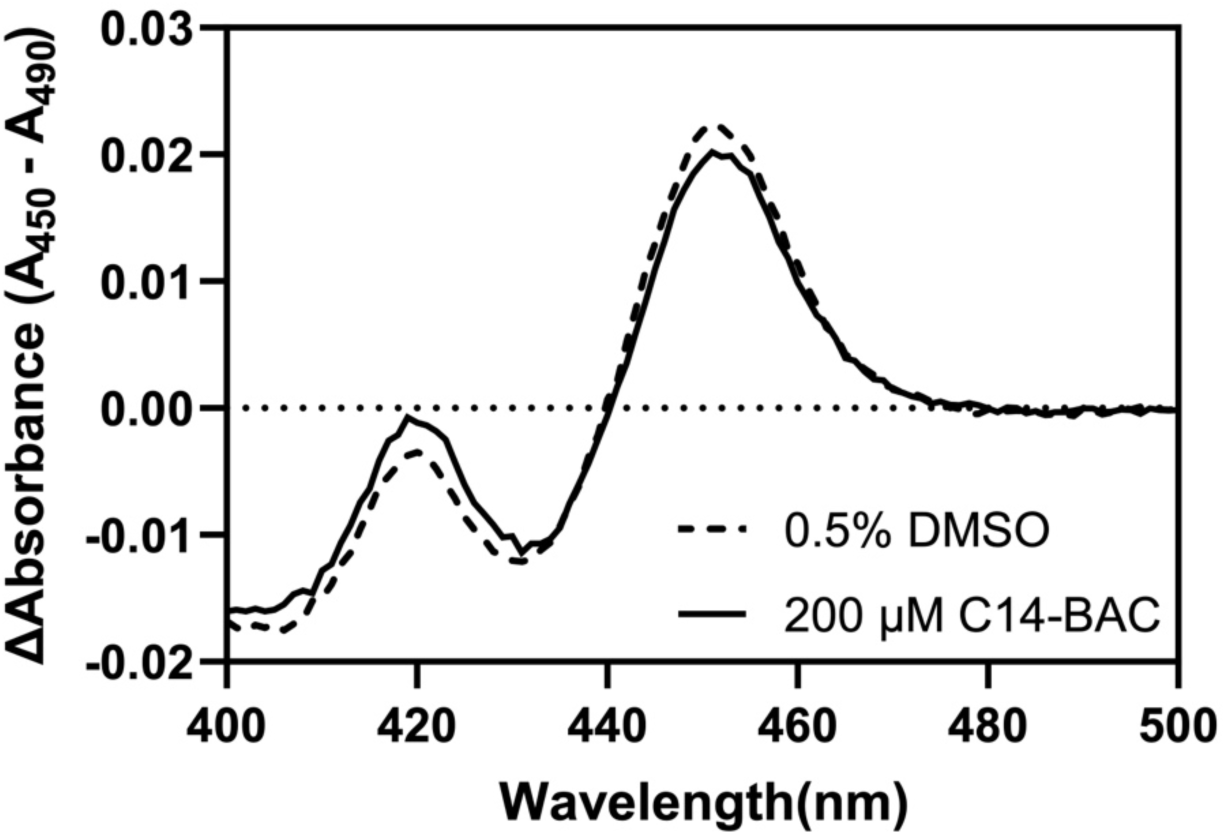
The CO difference spectrum of HLM in the presence of C14-BAC. The spectrum was recorded after reduction with dithionite in the presence of 200 µM C14-BAC (solid line) or vehicle control (0.5% DMSO, dash line) in 0.8 mg/mL HLM.

## Discussion

Understanding the hepatic metabolism of BACs is crucial for assessing their toxicological risk, given their ubiquitous presence, increasing human exposure, and diverse toxicological profiles. This study builds upon the foundational work of Seguin et al.^3^ to provide deeper mechanistic insight into the chain-length-dependent metabolism and complex enzyme kinetics of C12-, C14-, and C16-BAC in HLM and rCYP enzymes. The kinetic analyses in HLM demonstrate that unlike C10-BAC, which strictly follows classical Michaelis-Menten kinetics,^3^ C12-BAC exhibits a decline in reaction velocity at high substrate concentrations, with a similar tendency observed for C14- and C16-BAC at the highest concentration tested (Figures 2.2). This inhibition was even more pronounced in the rCYP systems, where enzyme activity was almost completely suppressed, highlighting complex kinetic behaviors and a non-classical inhibition mechanism (Figure 3 and 2.5). The degree of BAC inhibition is highly dependent on the total protein concentration and the composition of the incubation system. The inclusion of HSA mitigated this inhibition observed in the rCYP incubations. Because BACs are highly bound to albumin, HSA may act as a “substrate reservoir” in the incubation system, regulating the free concentration of BACs and maintaining it below the inhibitory threshold.

Consequently, incubations conducted in the presence of HSA facilitated better model fitting and more robust parameter estimations (Tables 2.2 and 2.3), thereby enabling a more accurate assessment of the relative contributions of CYP4F2 and CYP4F11. Under these optimized conditions, rCYP4F11 exhibited significantly higher affinity for all three BACs and dominated the clearance for shorter-chain BACs compared to rCYP4F2. However, the two enzymes showed opposite chain-length trends. The catalytic efficiency of rCYP4F11 decreased approximately 4.5-fold from C12- to C16-BAC (Table 3), whereas rCYP4F2 displayed low (in buffer) or negligible (with HSA) C12-BAC metabolism (Figure 3) and a higher catalytic efficiency for C16- than C14-BAC (Table 2). These findings suggest that while shorter-chain BACs are predominantly metabolized by CYP4F11, CYP4F2 is expected to play a more important role in the overall ω-hydroxylation of longer-chain BACs.

However, the absolute kinetic parameters of the two enzymes are not directly comparable. The recombinant enzymes were expressed in different systems: rCYP4F2 in an *E. coli* expression system (Bactosomes^TM^ EasyCYP^TM^) and rCYP4F11 in an insect cell system (High Five^TM^ cells). Due to the drastically different lipid, protein, and cytochrome P450 reductase (CPR) compositions of these systems, the estimated kinetic parameters and catalytic efficiencies are not directly comparable across two different recombinant enzyme environments, ^26–28^ and for the same reason they cannot be extrapolated directly to in vivo. However, the opposite chain-length preferences of the two enzymes, together with the higher abundance of CYP4F2 than CYP4F11 (14.3 and 8.4 pmol/mg HLM, respectively)^20^ suggest that CYP4F2 likely plays a more important role for longer-chain BACs. Collectively, these results indicate that the relative contribution of individual CYP4F isoforms to hepatic ω-hydroxylation is highly dependent on the BAC alkyl chain length. Whereas CYP4F11 is the primary enzyme responsible for the clearance of shorter-chain BACs, the contribution of CYP4F2 to total ω-hydroxylation increases progressively with BAC alkyl chain length.

BACs inhibited both ω- and (ω-1)-hydroxylase pathways in HLM (Figure 2) as well as rCYP1A2 and rCYP3A4, indicating a system-wide non-classical inhibition. The lack of the IC_50_ separation at low and high probe substrate concentrations in the rCYP1A2 (Figure 5) and rCYP3A4 (Supplemental Fig. 6) systems indicates that this system-wide inhibition by BACs is primarily non-competitive. This observation aligns with recent findings by Xu et al.,^29^ who reported that BACs exert non-competitive CYP19A1 inhibition in an alkyl chain length-dependent manner. Furthermore, treatment of HLM with a high concentration of C14-BAC (200 µM) did not denature P450 as assessed by the CO-binding spectrum (Figure 6). Collectively, these data revealed an atypical inhibitory mechanism involving neither direct active-site binding nor enzyme denaturation. Because inhibition occurred across CYP families (1A2, 3A4, 4F) through a non-competitive mechanism, BACs may act as broad, pan-CYP inhibitors at high concentrations, not as inhibitors specific to individual enzymes.

The inhibition did not scale with BAC lipophilicity. In HLM, C12-BAC inhibited enzyme activity at lower concentrations, whereas the more lipophilic C14- and C16-BAC induced inhibition at higher concentrations and/or was not markedly more severe (Figure 2). Likewise, C12- and C16-BAC in rCYP1A2 (Figure 5) and C16-BAC in rCYP3A4 (Supplemental Fig. 6) all exhibited comparable IC50 values. This indicates that the inhibitory mechanism is less likely to be driven by physical membrane disruption dictated by simple lipophilicity (e.g., detergent-mediated membrane disruption). Furthermore, the decrease in metabolism at high BAC concentrations is unlikely due to micelle formation. Because the highest concentration used in our kinetic assays (128 μM) was well below the known CMC values for the tested BACs (0.4 to 8.3 mM),^30^ the substrates remained as free molecules across the incubations.

Chain length did, however, affect the shape of the inhibition. Despite sharing a predominantly non-competitive mechanism, C16- and C12-BAC exhibited markedly different Hill coefficients and dose-response shapes across rCYP1A2 and rCYP3A4. In both enzymes, C16-BAC exhibited a remarkably steep slope with Hill coefficients of 4.3 to 9.0 in rCYP1A2 (Figure 5C) and 3.9 to 6.6 in rCYP3A4 (Supplemental Fig. 6C, D). In contrast, C12-BAC inhibited rCYP1A2 more gradually (Hill coefficients of 1.5 to 1.7, Figure 5B) but showed pathway- and substrate concentration-dependent atypical inhibition in rCYP3A4 (Supplemental Fig. 6E, F). This difference between isoforms may reflect their substrate selectivity. Unlike CYP1A2, which does not metabolize BACs, CYP3A4 has minor activity toward the shorter-chain C10-BAC but does not metabolize the longer-chain C16-BAC.^3^ Therefore, short-chain C12-BAC may interact with the CYP3A4 active site, which could account for its atypical inhibition of rCYP3A4.

As an alternative explanation, we hypothesize that the mechanism is primarily driven by interruption of CYP-CPR electron transfer. Because BACs are positively charged quaternary ammoniums, they may interfere with the essential electron transfer between CYP and CPR required for CYP-mediated metabolism. CPR is a diflavin-containing (FMN, FAD) reductase that receives electron-reducing equivalents from NADPH. The transfer of electrons involves specific interactions between the positively charged proximal surface near the CYP heme and the negatively charged FMN domains of CPR.^31,32^ Furthermore, the interaction of NADPH-CPR with the CYP enzyme is dependent upon the surface charge of the liposomal membrane, with a negatively charged membrane environment being required for optimal activity.^33,34^ The introduction of cationic BACs could reduce the local negative charge of the membrane around the CYP enzymes, thereby disrupting the CYP-CPR electron transfer and subsequently inducing a decrease in enzyme activity. The inhibition was also much less pronounced in HLM than in the rCYP systems, which may reflect differences in total protein content and in CPR and cytochrome b5 content relative to the individual CYP enzyme. However, our current systems do not have purified enzymes and thus do not allow us to test the interactions between CYP and CPR.

HSA appears to influence BAC kinetics in two ways. First, HSA relieved BAC-induced enzyme inhibition at high concentrations (Figure 3), likely because the high albumin binding of BACs reduced the free concentration available to perturb the CYP-CPR environment. Second, in the presence of HSA, rCYP4F2 reached a plateau for C14- and C16-BAC at a maximal velocity approximately 2-fold lower than the peak velocity observed in buffer (Figure 3). A lower maximal velocity in the presence of a binding protein has also been reported for CYP2C9-mediated diclofenac hydroxylation with FABP1, and it persisted when analyzed against measured unbound substrate concentrations.^35^ This suggests that HSA may affect rCYP4F2 activity beyond lowering the free BAC concentration, possibly by altering CYP-CPR interactions, although this was not tested here. Kinetic parameters obtained with HSA are based on nominal concentrations and should be interpreted as apparent values.

In conclusion, this study demonstrates that the kinetics of ω-hydroxylation of BACs by CYP4F2 and CYP4F11 are chain-length dependent, with increasing contribution from CYP4F2 for the metabolism of long-chain BACs. The kinetics also reveal a complex, system-wide inhibitory profile, which can be effectively mitigated by HSA supplementation. We show that this inhibition does not involve direct competition at the CYP active site, nor does it cause CYP denaturation. Instead, it is likely mediated by alternative mechanisms such as interference with CYP-CPR electron transfer. These findings are critical for assessing the human health risks of BAC exposure, particularly concerning potential drug-BAC interactions and toxicity in individuals who are poor metabolizers of BACs due to genetic variations in CYP4F2 and CYP4F11.

## Acknowledgement

Research reported in this work was supported by the National Institute of Environmental Health Sciences of the National Institutes of Health under grant numbers R01ES031927 and R01ES035021. A total of 100 percent of this project was financed with federal funds.

## Author contributions

Linxi Zhu: Investigation, Formal analysis, Data curation, Visualization, Writing –original draft. Ryan P. Seguin: Conceptualization, Methodology, Validation, Supervision, Writing – review & editing. Kona Stefanik: Investigation. Dieter Lang: Resource, Writing – review & editing; Natalia Jungmann: Resource, Writing – review & editing; Libin Xu: Conceptualization, Funding acquisition, Project administration, Supervision, Writing – review & editing.

## Abbreviations

BAC: benzalkonium chloride
HLM: human liver microsomes
CYP: cytochrome P450
rCYP: recombinant cytochrome P450
CO: carbon monoxide
HAS: human serum albumin

