## Supplemental Figures for "Chain Length-Dependent Atypical Kinetics in the CYP4F-Catalyzed ω-Oxidation of Benzalkonium Chlorides"

Corresponding author: Libin Xu, Ph.D.; E-mail: libinxu@uw.edu; Phone: (206) 543-1080

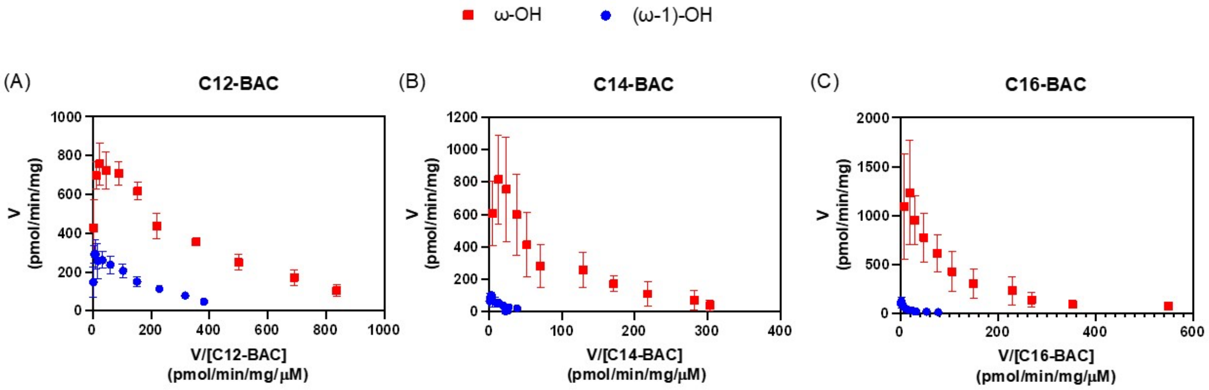


**Supplemental Fig. 1. Eadie-Hofstee plots for BACs ω- and (ω−1)-hydroxylation by HLM.** Initial rates of ω- and (ω−1)-hydroxylation for (A) C12-BAC, (B) C14-BAC, and (C) C16-BAC were determined in NADPH-supplemented HLM (0.2 mg/mL) across a substrate concentration range of 0.125 to 128 μM. Velocities at each concentration were determined by linear regression of the initial linear phase of product formation. Data points represent the mean ± standard deviation (SD) (n = 3), whereas solid lines/curves are from model fitting. When not visible, error bars are contained within the data point.

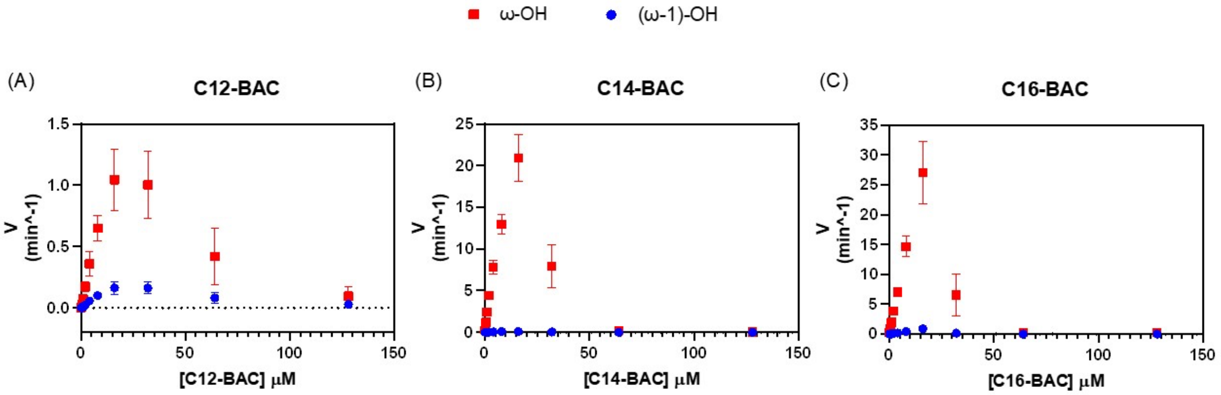


**Supplemental Fig. 2. Kinetics of BAC ω- and (ω−1)-hydroxylation in rCYP4F2.** Initial rates of ω- and (ω−1)-hydroxylation for (A) C12-BAC, (B) C14-BAC, and (C) C16-BAC were determined in NADPH-supplemented HLM (0.2 mg/mL) across a substrate concentration range of 0.125 to 128 μM. Velocities at each concentration were determined by linear regression of the initial linear phase of product formation. Data points represent the mean ± standard deviation (SD) (n = 3). When not visible, error bars are contained within the data point.

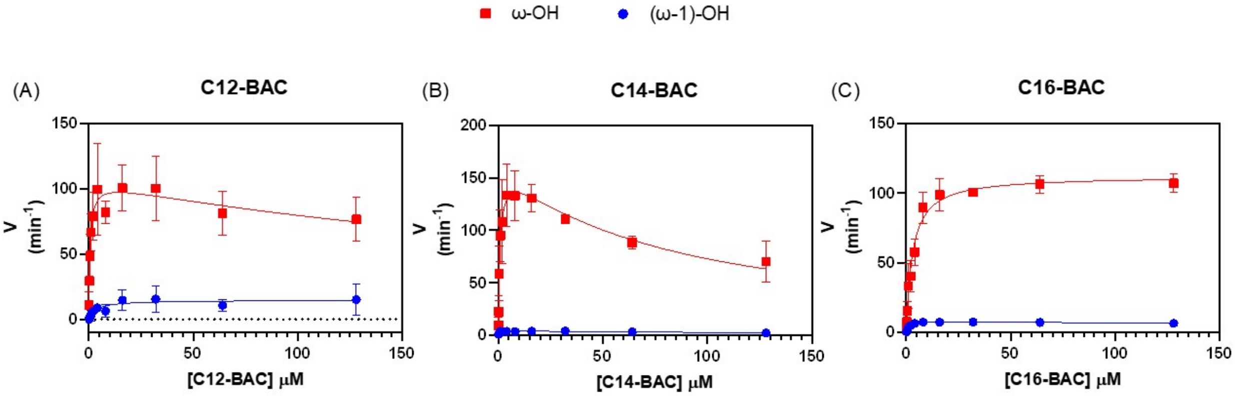


**Supplemental Fig. 3. Kinetics of BAC ω- and (ω−1)-hydroxylation in rCYP4F11.** Initial rates of ω- and (ω−1)-hydroxylation for (A) C12-BAC, (B) C14-BAC, and (C) C16-BAC were determined in NADPH-supplemented HLM (0.2 mg/mL) across a substrate concentration range of 0.125 to 128 μM. Velocities at each concentration were determined by linear regression of the initial linear phase of product formation. Data points represent the mean ± standard deviation (SD) (n = 3). When not visible, error bars are contained within the data point.

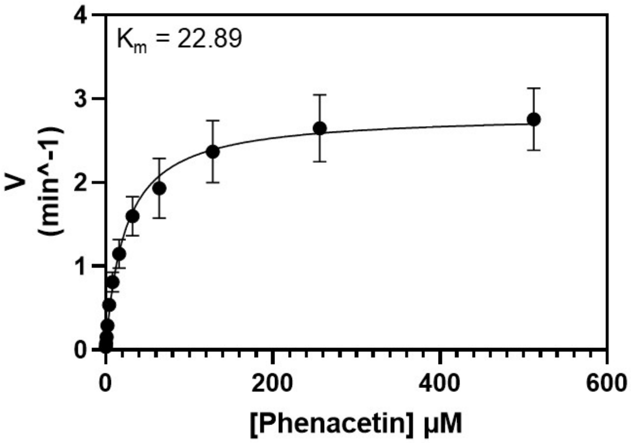


**Supplemental Fig. 4. Kinetics of phenacetin O-deethylation in rCYP1A2.** Initial rates of acetaminophen formation were measured in NADPH-supplemented rCYP1A2 (10 nM) across a phenacetin concentration range of 0.25 to 512 µM. Velocities at each concentration were determined by linear regression of the initial linear phase of product formation. Data points represent the mean ± SD (n = 3), whereas the solid curve represents the best-fit Michaelis-Menten model. When not visible, error bars are contained within the data point.

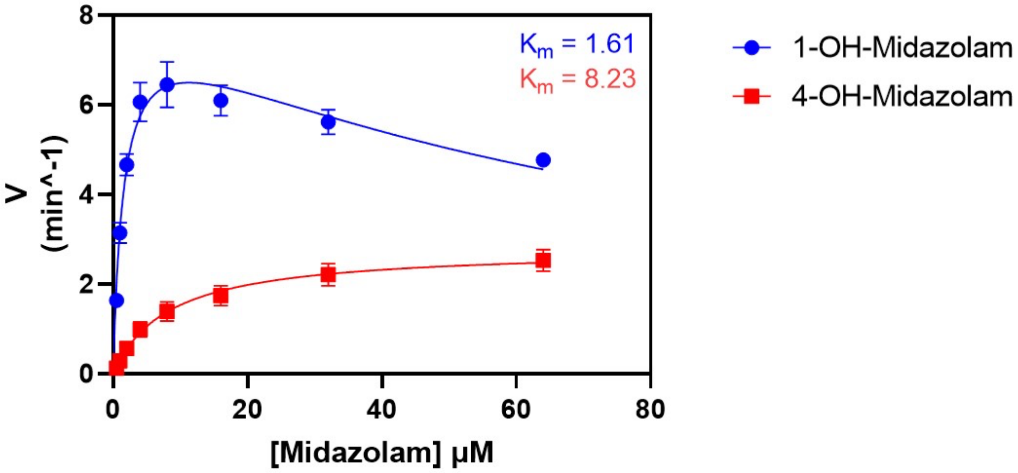


**Supplemental Fig. 5. Kinetics of midazolam hydroxylation in rCYP3A4.** Initial rates of 1-OH-midazolam (blue circles) and 4-OH-midazolam (red squares) formation were measured in NADPH-supplemented rCYP3A4 (10 nM) across a midazolam concentration range of 0.5 to 64 µM. Velocities at each concentration were determined by linear regression of the initial linear phase of product formation. Data points represent the mean ± SD (n = 3). Solid curves represent nonlinear regression fits using the substrate inhibition model for 1-OH-midazolam and the classical Michaelis-Menten model for 4-OH-midazolam. When not visible, error bars are contained within the data point.

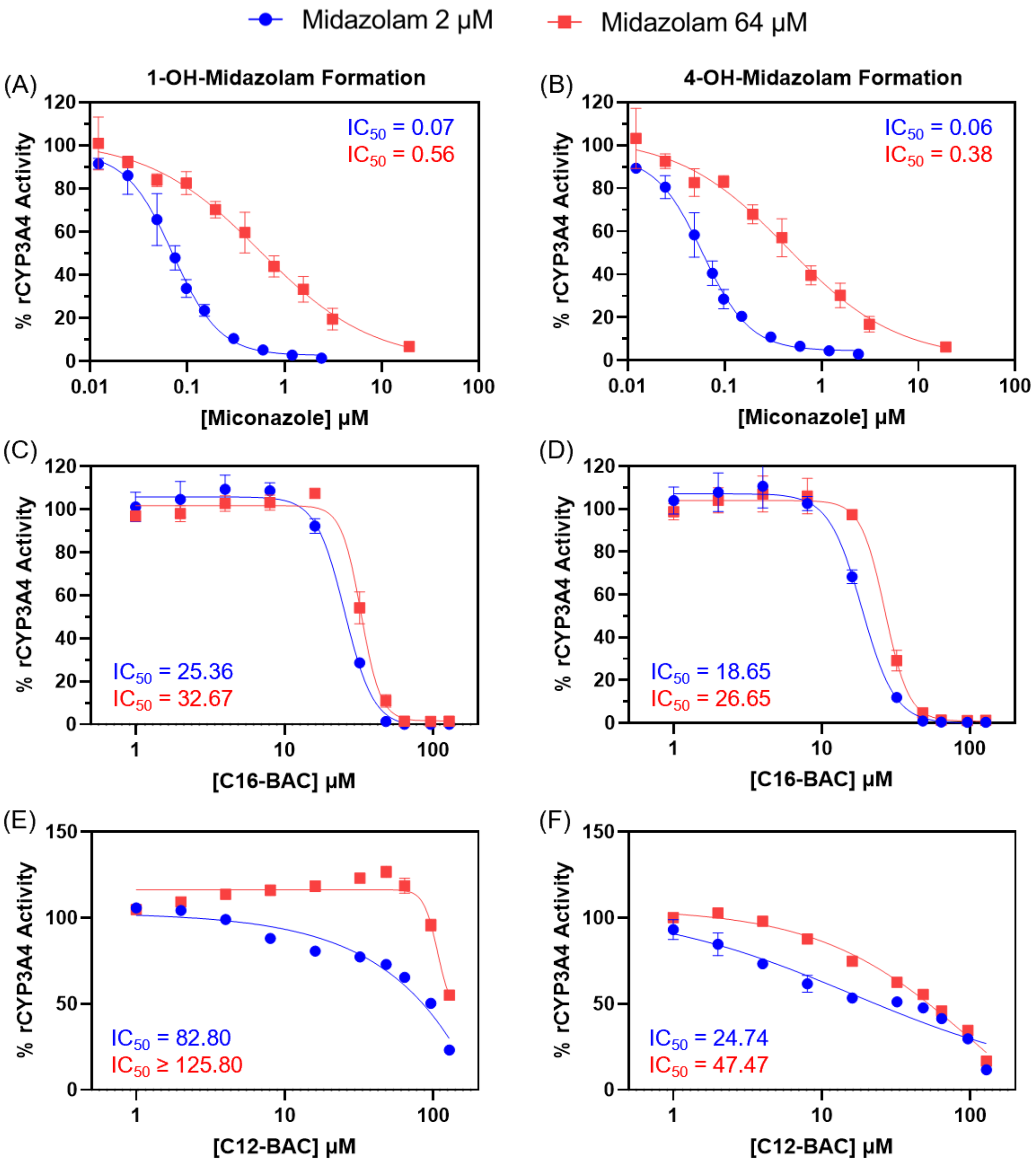


**Supplemental Fig. 6. Inhibition of rCYP3A4-mediated 1-OH-midazolam (A, C, E) and 4-OH-midazolam (B, D, F) formation by (A, B) the competitive inhibitor control miconazole, (C, D) C16-BAC, and (E, F) C12-BAC.** Reactions were conducted in 10 nM rCYP3A4 at two midazolam concentrations: 2 µM (blue circles) and 64 µM (red squares). Data points represent the mean ± SD (n = 3), and solid curves represent nonlinear regression fits. Estimated $IC_{50}$ values (µM) are shown in each panel.
